# Enhanced Frontotemporal Connectivity During Anomalous Sentence Processing Is Associated with Lower Cognitive Performance in Cochlear Implant Users

**DOI:** 10.64898/2026.12.04.771513

**Authors:** Jamal Esmaelpoor, Maureen J. Shader

## Abstract

**Objective:** Cochlear implant (CI) users rely on semantic context to compensate for degraded auditory input, yet the neural mechanisms underlying semantic processing remain poorly understood. This study investigated task-related functional connectivity during meaningful and anomalous sentence processing using functional near-infrared spectroscopy (fNIRS), focusing on its association with cognitive performance.

**Methods:** Sixteen adult CI users completed an auditory language task comprising semantically meaningful, semantically anomalous, and silence conditions. Functional connectivity matrices were constructed using Pearson correlations between fNIRS channels. Network-Based Statistics (NBS) identified condition-related connectivity differences. Mean connectivity within the detected subnetwork was compared across conditions and correlated with speech-recognition and cognitive scores. Node strength and clustering coefficient were also evaluated.

**Results:** NBS identified a significant, distributed frontotemporal subnetwork comprising 27 nodes and 42 edges with increased connectivity during anomalous sentence processing relative to silence, whereas no significant subnetwork was detected for meaningful sentences. Mean connectivity within this subnetwork increased consistently across all participants during anomalous processing. Importantly, greater connectivity enhancement was strongly associated with poorer cognitive performance in the domain of working memory.

**Conclusion:** Anomalous sentence processing was associated with enhanced connectivity within a distributed frontotemporal subnetwork, with greater connectivity changes linked to poorer working-memory performance. This association may reflect increased reliance on working-memory processes when incoherent semantic cues limit automatic speech processing. These findings highlight the potential of task-based fNIRS connectivity analysis for characterizing individual differences in language-related brain network responses in CI users.

## 1. Introduction

Successful speech comprehension relies on the integration of incoming auditory information along with preexisting linguistic knowledge and prior experience. This integration process is particularly important for cochlear implant (CI) users, who receive a spectrally degraded representation of speech and therefore cannot rely solely on bottom-up acoustic information. Instead, successful speech understanding often depends on the ability to utilize semantic context, linguistic expectations, and other top-down cognitive mechanisms to compensate for limitations in the auditory signal (Fernandez et al., 2024; Moberly et al., 2023).

A large body of evidence has demonstrated that semantic context substantially improves recognition of degraded speech. Behavioural studies have demonstrated that CI users benefit substantially from semantic context, which can compensate for limitations in the available acoustic information and facilitate word recognition (Amichetti et al., 2018; Patro & Mendel, 2018). Furthermore, Dingemanse & Goedegebure (2019) reported that CI users relied more heavily on contextual information than normal-hearing listeners, highlighting the importance of top-down processing in this population. Compared with semantically anomalous sentences (i.e., intact syntax with incoherent semantics), meaningful sentences are recognized more accurately because contextual information allows listeners to constrain potential interpretations and generate expectations about upcoming words (Moberly et al., 2023). In CI users, this contextual benefit is particularly important, as meaningful sentences provide linguistic information that can compensate for ambiguity in the acoustic signal (Moberly & Reed, 2019). Consequently, speech recognition in CI users emerges from the interaction between bottom-up auditory processing and top-down semantic mechanisms rather than from auditory fidelity alone.

Recent theoretical accounts suggest that semantic context facilitates speech understanding through predictive processing. According to predictive coding frameworks, listeners continuously generate expectations about upcoming linguistic information based on the preceding context (Fernandez et al., 2024). When incoming speech matches these predictions, processing becomes more efficient and cognitive effort is reduced. Conversely, when expectations are violated, additional neural resources must be recruited to resolve the mismatch between predicted and observed input. Supporting this view, Winn (2016) demonstrated that semantic context reduces listening effort during speech perception, and that degraded auditory signals delay the benefit obtained from contextual information. Importantly, even when sentence recognition is ultimately successful, listeners may require additional processing time and further cognitive resources when semantic predictions cannot be effectively utilized(Winn, 2016).

The distinction between meaningful and anomalous sentences provides a useful framework for investigating these mechanisms. Meaningful sentences contain coherent semantic relationships that support contextual prediction and facilitate comprehension. In contrast, anomalous sentences are grammatically correct but semantically incoherent, thereby disrupting contextual prediction and limiting the usefulness of semantic expectations. Behavioural studies have consistently shown that anomalous sentences are more difficult to recognize than meaningful sentences in both normal-hearing listeners and CI users (Moberly et al., 2023; Moberly & Reed, 2019). Moreover, successful processing of anomalous speech appears to depend increasingly on executive functions such as inhibitory control, cognitive flexibility, and working memory, suggesting that additional cognitive resources are required when semantic context cannot guide comprehension (Pisoni & Kronenberger, 2021). Importantly, the ability to benefit from semantic context has also been associated with individual cognitive abilities. Dingemanse & Goedegebure (2019) demonstrated that the use of contextual information during sentence recognition in CI users was associated with verbal working-memory capacity, while (Başkent et al., 2016) highlighted the potential processing costs associated with cognitive compensation during degraded speech perception.

Neuroimaging studies provide further evidence that semantically demanding language tasks recruit a distributed fronto-temporal network. Regions within the inferior frontal gyrus, posterior temporal cortex, and medial frontal cortex have repeatedly been implicated in semantic control, contextual integration, and the resolution of semantic conflict (Kuhnke et al., 2017; Liu et al., 2025). Semantic violations and unexpected linguistic inputs have been associated with increased engagement of frontal and temporal language regions, reflecting the additional neural resources required to inhibit incorrect predictions and integrate incongruent information (Kuhnke et al., 2017). More recently, Liu et al. (2025) demonstrated that semantic performance is best explained by interactions among inferior frontal, medial frontal, and posterior temporal regions rather than activity within any single area, highlighting the importance of network-level communication during semantic processing.

While previous studies have largely focused on regional activation or behavioural performance, growing evidence suggests that language comprehension depends critically on interactions among distributed brain regions (Hagoort, 2014; Turken & Dronkers, 2011). Task-based functional connectivity provides a means of characterizing these interactions by quantifying coordinated activity between cortical regions during cognitive processing. Importantly, task-related connectivity has been shown to reveal network organization that is more specific to ongoing cognitive demands compared to resting-state connectivity alone (Tran et al., 2018). Such approaches may therefore be particularly useful for investigating how semantic context influences communication among language-related brain regions during speech perception.

Despite extensive evidence that meaningful and anomalous sentences engage different cognitive mechanisms, relatively little is known about how large-scale functional brain networks reorganize under these conditions in CI users. Given the degraded auditory input and subsequent increased reliance on semantic context and predictive processing in CI users, understanding the network-level mechanisms supporting speech comprehension may provide important insights into successful adaptation to degraded auditory input. A greater understanding of the networks engaged during listening may also help explain some of the variability in CI speech-perception outcomes. The present study used functional near-infrared spectroscopy (fNIRS) to investigate task-related functional connectivity during meaningful and anomalous sentence processing in cochlear implant users. Functional connectivity networks associated with each condition were compared against a silence baseline using Network-Based Statistics (NBS) to identify connected subnetworks exhibiting condition-related differences (Zalesky et al., 2010). To further characterize these differences, mean connectivity within the NBS-identified subnetwork was evaluated across experimental conditions, and the distribution of detected connections within and between cortical regions of interest was examined. Additionally, graph-theoretical measures, including average node strength and weighted clustering coefficient, were calculated to characterize overall connectivity strength and local interconnectedness (Costantini & Perugini, 2014; Fornito et al., 2016). We hypothesized that anomalous sentence processing would be associated with greater frontotemporal functional connectivity than meaningful sentence processing, reflecting increased semantic-control demands when contextual expectations are violated. Finally, exploratory analyses investigated whether task-related changes in subnetwork connectivity were associated with individual differences in speech-recognition performance and cognitive abilities.

## 2. Method and Materials

### 2.1 Participants

Sixteen adult CI users between the ages of 22 and 87 (mean = 58.8 yrs ± 21 yrs) participated in this study. Participant demographic information is reported in Table 1. All participants were required to have at least 6 months of experience with their CI device. Four participants were classified as having a pre-lingual age of acquisition of hearing loss (prior to 3 years of age), the remaining participants acquired hearing loss post-lingually. Unilateral, bimodal (CI + hearing aid), and bilateral CI users were included. Five participants were bilaterally implanted and completed the study procedures using both devices. Seven bimodal participants removed their contralateral hearing aid prior to testing. All participants were native speakers of American English and reported no known neurological conditions. The study was conducted in full compliance with Purdue University’s Institutional Review Board (IRB Protocol No. IRB-2022-687). All participants were compensated for their time and provided informed consent prior to testing.

**Table 1:** Participant Demographic Information.

| **Subject Code** | **Age (yrs)** | **Sex** | **Implant Side** | **CI Manufacturer** | **Age at Hearing Loss Onset (yrs)** | **Age of Implantation (yrs)** | **Duration of hearing Loss (yrs)** | **Aetiology** |
|---|---|---|---|---|---|---|---|---|
| **C001** | 25 | Female | Left | Cochlear Americas | 0 | 1.5 | 1.5 | Unknown |
| **C002** | 49 | Male | Bilateral | Cochlear Americas | 1 | 48 | 47 | Meningitis |
| **C003** | 74 | Male | Right | Advanced Bionics | 45 | 68 | 23 | Unknown |
| **C004** | 78 | Female | Left | Advanced Bionics | 34 | 76 | 42 | Unknown |
| **C005** | 87 | Male | Bilateral | Cochlear Americas | 20 | 77 | 57 | Hereditary |
| **C006** | 69 | Female | Right | Cochlear Americas | 25 | 67 | 42 | Otosclerosis |
| **C007** | 75 | Male | Bilateral | Cochlear Americas | 35 | 73 | 38 | Noise Exposure |
| **C008** | 40 | Female | Left | Advanced Bionics | 22 | 39 | 17 | Unknown |
| **C009** | 22 | Female | Right | Cochlear Americas | 0 | 1 | 1 | Connexin 26 |
| **C010** | 76 | Male | Left | Advanced Bionics | 38 | 71 | 33 | Meniere's Disease |
| **C011** | 69 | Female | Bilateral | Cochlear Americas | 42 | 60 | 18 | Unknown |
| **C012** | 80 | Male | Left | Advanced Bionics | 59 | 74 | 15 | Noise Induced |
| **C013** | 32 | Female | Right | Advanced Bionics | 24 | 31 | 7 | Unknown |
| **C014** | 68 | Male | Right | Cochlear Americas | 35 | 67 | 32 | Unknown |
| **C015** | 41 | Female | Left | Cochlear Americas | 0 | 29 | 29 | Unknown |
| **C016** | 57 | Female | Bilateral | Cochlear Americas | 5 | 57 | 52 | Unknown |

### 2.2 Behavioural Speech Recognition and Cognitive Assessments

Participants were asked to repeat single sentences from both meaningful and anomalous sentence corpora to establish individual speech-recognition scores. The meaningful stimuli were single sentences taken from the AzBio sentence material (Spahr et al., 2012). The AzBio is a standardized clinical sentence-recognition measure comprised of lists of twenty individual sentences recommended for clinical use in the CI population. Each participant responded <u>to</u> 40 individual AzBio sentences (two, 20-sentence lists). The anomalous stimuli were single sentences taken from the Harvard-Anomalous (Harvard-A) sentence material (Pisoni & Kronenberger, 2021). The anomalous material contains sentences originally developed by Herman & Pisoni (2003) where each sentence preserve<u>s</u> the syntactic structure of meaningful sentences but contain<u>s</u> sequences of semantically incompatible words. Each participant responded to 40 individual Harvard-A sentences. Sentence recognition material was presented over a loudspeaker positioned directly in front of the listener at an intensity of 60 dBA. Participants were instructed to listen to each sentence and to repeat it to the best of their ability. Their responses were recorded and scored for accuracy as the percentage of words correctly repeated divided by the total number of words contained within the 40 sentences. The behavioural speech recognition portion of the experiment was designed to replicate best-practice speech-recognition assessment procedures used in the audiology clinic.

Cognitive function was assessed with five subtests from the Wechsler Adult Intelligence Scale, Fourth Edition (Hartman, 2009). Working memory was measured with Digit Span (Forward, Backward, and Sequencing) and Arithmetic subtests. Processing speed was measured with Symbol Search and Coding subtests. All subtests were given by a trained examiner in a quiet room following the standard procedure in the WAIS-IV administration manual prior to the auditory experiment. Digit Span and Arithmetic items were presented orally. Arithmetic items were solved mentally without paper and pencil, with a 30-second limit per item. Symbol Search and Coding were paper-and-pencil tasks, each with a 120-second limit. The Digit Span raw score was the sum of correct trials across the Forward, Backward, and Sequencing tasks. The Symbol Search raw score was the number of correct responses minus the number of incorrect responses. The Coding raw score was the number of correctly completed symbols. Each raw score was then converted to an age-corrected scaled score using the WAIS-IV normative tables for each participant’s age band.

### 2.3 Neuroimaging task

Participants completed an auditory language-processing neuroimaging task consisting of three experimental conditions: meaningful sentences, anomalous (nonsense) sentences, and silence baseline trials (Figure 1). During sentence trials, participants listened to 3-4 spoken sentences lasting approximately 8 seconds. Meaningful stimuli consisted of sentences taken from the Connected Speech Test (Cox et al., 1987), such that each trial of 3-4 concatenated sentences were all semantically related to specific topic. An example of a meaningful trial during the neuroimaging task is, *The wolf is a member of the dog family. A wolf looks like a skinny wild dog. It has a wide head and pointed nose.* Anomalous stimuli consisted of sentences taken from the Harvard-A corpus. Because the anomalous material contain semantically incompatible words within each individual sentence, the 3-4 concatenated sentences making up each trial were not semantically related. An example of an anomalous trial is, *Trout is straight and also writes brass. Cloth and floor like each snapper. The fence began to float while soon.* Following each sentence trial, a short interstimulus interval (ISI) of 6–9 seconds was presented, after which participants completed a word-monitoring task lasting 4 seconds. During the word-monitoring task, a target word was displayed on the screen and participants indicated, via button press, whether the word had been present in the preceding trial. The left and right armrest buttons corresponded to “yes” and “no” responses, respectively. Silence trials consisted of 5-second silent intervals and served as the resting-state baseline condition.

**Figure 1.**
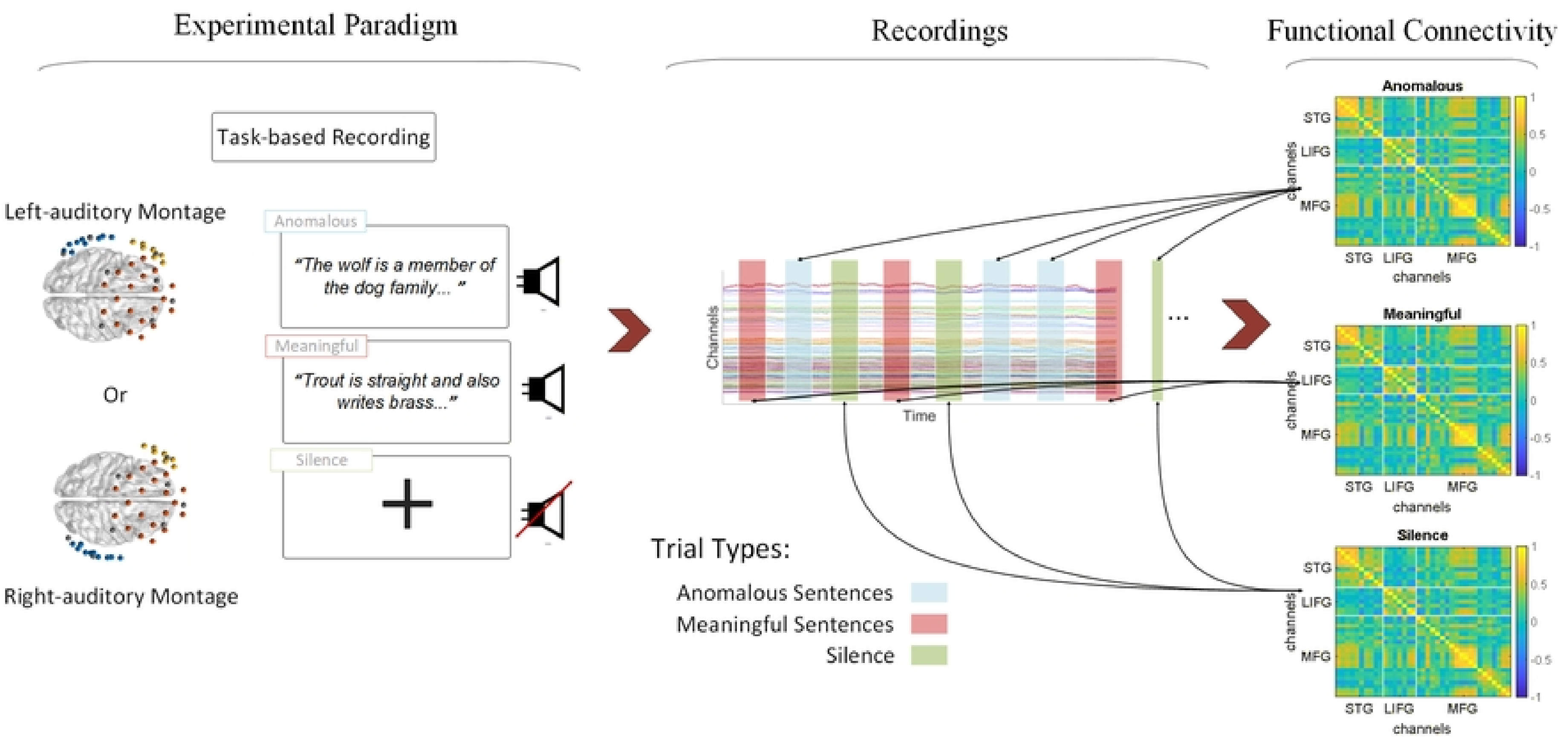
Overview of the experimental paradigm and functional connectivity (FC) construction pipeline. Participants completed a task-based fNIRS recording paradigm involving anomalous sentences, meaningful sentences, and silence baseline trials. Depending on cochlear implant laterality, either the left auditory cortex or the right auditory cortex, selected for each participant as the auditory cortex contralateral to their implanted ear. The montage for the frontal regions of interest was consistent across all participants. During the experiment, participants listened to spoken sentences or silence intervals while hemodynamic responses were recorded from frontal and temporal cortical regions. Task-specific epochs corresponding to anomalous, meaningful, and silence conditions were segmented from the continuous recordings and concatenated across trials to generate condition-specific time series. Weighted FC adjacency matrices were subsequently constructed using Pearson correlation coefficients between channel time series. Example FC matrices for the three experimental conditions are shown on the right, with channels grouped according to the superior temporal gyrus (STG), left inferior frontal gyrus (LIFG), and middle frontal gyrus (MFG) regions of interest.

The experiment included 20 meaningful sentence trials, 20 anomalous sentence trials, and 20 silence trials, resulting in a total of 60 trials presented in pseudorandom order. Consecutive trials were separated by a longer ISI of 15–30 seconds to allow the hemodynamic response to return toward baseline. The total duration of the experiment was approximately 30 minutes. Event markers were recorded throughout the experiment to identify stimulus presentation and response periods for subsequent analysis.

### 2.4 fNIRS Data Acquisition

Hemodynamic activity was recorded using a NIRx NIRSport 2 continuous-wave NIRSport2 functional near-infrared spectroscopy (fNIRS) system (NIRSport2, NIRx Medizintechnik GmbH, Berlin, Germany) during completion of the auditory language-processing task. Data were acquired at a sampling rate of 5.813 Hz using wavelengths of 760 and 850 nm. The device uses 14 light-emitting diode (LED) sources and 15 avalanche photodiode (APD) detectors. The montage consisted of 41 long-separation channels and 8 short-separation channels, with an average source–detector separation distance of approximately 3 cm for long channels and 8 mm for short channels.

Two montage configurations were used depending on cochlear implant (CI) laterality: a right-auditory montage for participants with left-sided implants and a left-auditory montage for participants with right-sided implants. The montages were specifically designed such that the superior temporal gyrus (STG) coverage was positioned over the hemisphere contralateral to the implanted ear, enabling consistent assessment of contralateral auditory cortical activity across participants (Shader et al., 2022). To achieve this, temporal cortical coverage was mirrored across the midline between the two montage configurations while source-detector channels covering frontal brain regions remained consistent for all montages. This configuration preserved comparable sampling of frontal and temporal regions. This mirrored design enabled the same analysis pipeline and region-of-interest (ROI) framework to be applied consistently across subjects irrespective of implant laterality. The participant cohort included 6 left-CI, 5 right-CI users, and 5 bilateral CI users. For the bilateral users, the montage was selected for coverage over the auditory cortex contralateral to their preferred (i.e., better performing) implant.

The recording montage primarily covered frontal and temporal regions associated with auditory and language processing. Analyses focused on three predefined regions of interest (ROIs): the inferior frontal gyrus (IFG), middle frontal gyrus (MFG), and superior temporal gyrus (STG). Of the 41 long-separation channels, 37 channels belonging to these ROIs were included in the present analyses, while four channels outside the predefined ROIs were excluded. Short-separation channels were used to account for superficial physiological signals during preprocessing. Figure 2 illustrates the channel montages and ROI definitions.

**Figure 2:**
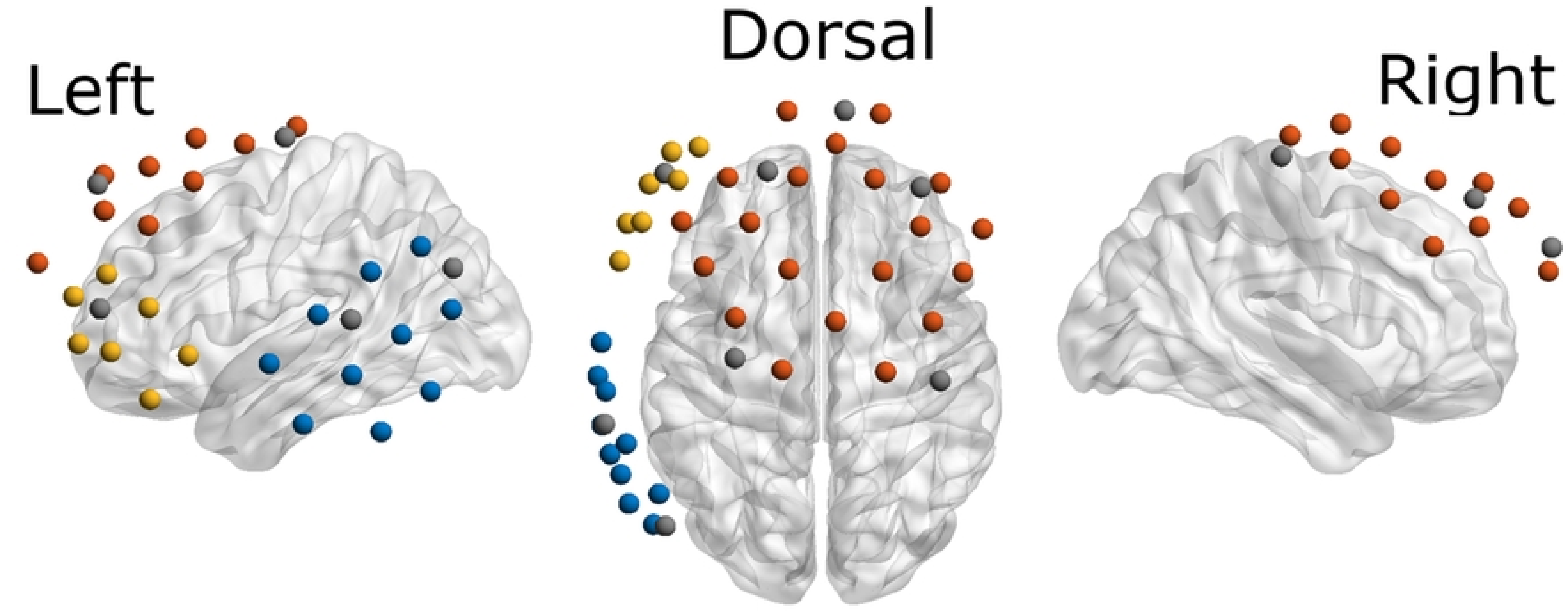
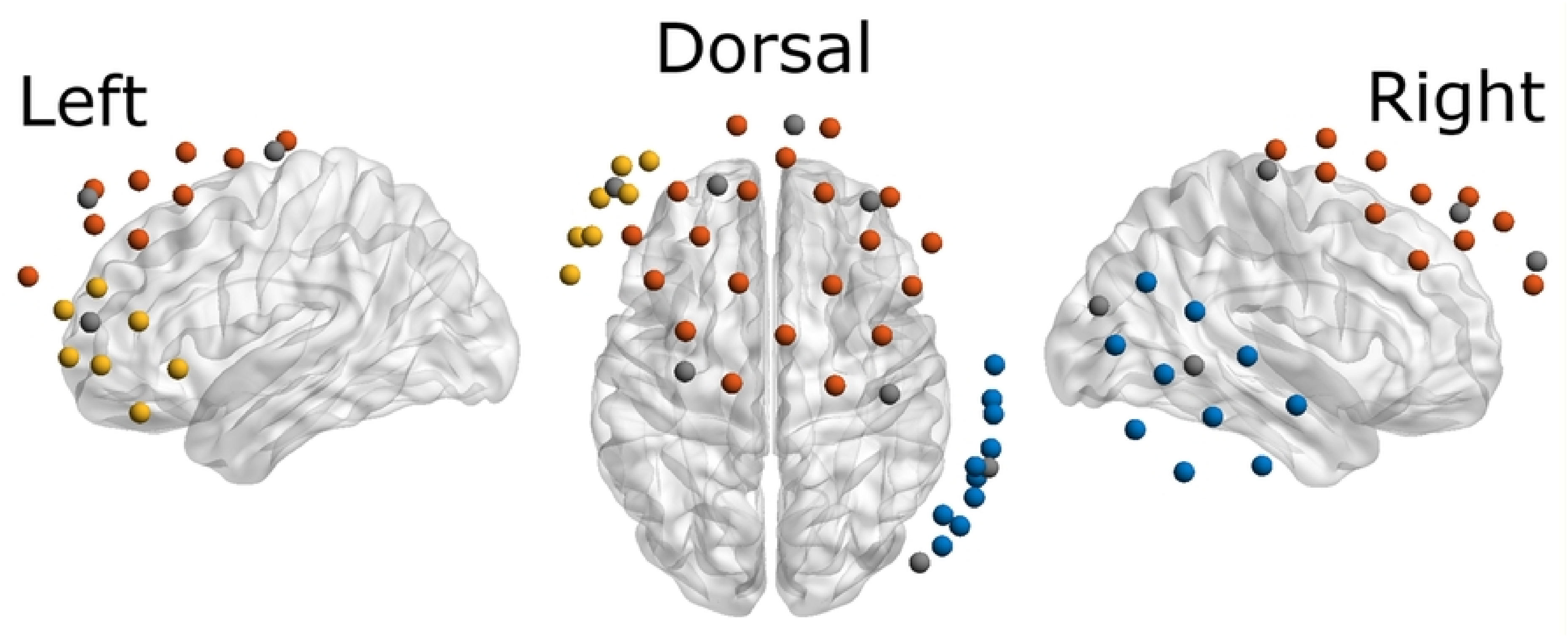
fNIRS recording montages used for participants with (a) right cochlear implants and (b) left cochlear implants. The montage covered cortical regions associated with auditory and speech processing. Channels assigned to the inferior frontal gyrus (IFG) are shown in yellow, left or right temporal/posterior temporal regions in blue, and remaining cortical regions in orange. Gray markers indicate short-separation channels used to account for extracerebral physiological signals. (a) Recording montage for right cochlear implant recipients (b) Recording montage for left cochlear implant recipients

### 2.5 Data Preprocessing

Data preprocessing was performed in MATLAB using the Near-Infrared Spectroscopy (NIRS) Toolbox (Santosa et al., 2018). Raw fNIRS recordings were first converted to optical density signals. Channel quality was then assessed using the scalp coupling index (SCI) (Pollonini et al., 2014), with channels showing SCI values below 0.4 considered poor quality and excluded from further analysis. To reduce motion-related artifacts, the temporal derivative distribution repair (TDDR) method was applied to the remaining channels (Fishburn et al., 2019). The corrected optical density signals were subsequently converted into concentration changes of oxyhemoglobin (HbO) and deoxyhemoglobin (HbR) using the modified Beer–Lambert law (Kocsis et al., 2006). Because long-separation channels contain both cortical hemodynamic activity and systemic physiological signals, additional preprocessing steps were implemented to minimize non-neural artifacts, including contributions from cardiac pulsation, respiration, Mayer waves, and slow baseline drifts. Short-channel regression was first applied by regressing all individual short-separation channel signals from long-separation channels for both HbO and HbR signals to reduce superficial physiological contamination (Santosa et al., 2020). The signals were then temporally filtered using an 8th-order infinite impulse response (IIR) Butterworth band-pass filter with cutoff frequencies of 0.02–0.20 Hz to suppress low-frequency drift and high-frequency physiological noise (Zalesky & Breakspear, 2015).

### 2.6 Functional Connectivity Matrix Construction

Functional connectivity (FC) adjacency matrices were constructed separately for the meaningful, anomalous, and silence baseline conditions (Figure 1). For each condition, task-related time series were generated by concatenating individual trial epochs across all trials belonging to that condition. Each epoch consisted of a 25-s interval beginning at trial onset in order to capture the full hemodynamic response associated with sentence processing and the subsequent response period. FC between pairs of channels was quantified using Pearson correlation coefficients calculated from the concatenated time series. Fisher transformation was subsequently applied to the correlation coefficients to improve the normality of connectivity weight distributions (Fisher, 1915) resulting in weighted connectivity matrices for each participant and condition. Channels were grouped according to the predefined superior temporal gyrus (STG), left inferior frontal gyrus (LIFG), and middle frontal gyrus (MFG) regions of interest.

### 2.7 Network-Based Statistical Analysis

Network-Based Statistics (NBS) was used to identify subnetworks showing significant differences in functional connectivity between task conditions and the silence baseline (Zalesky et al., 2010). NBS is a nonparametric statistical framework designed for graph-based neuroimaging data that controls for the family-wise error rate associated with multiple comparisons across network edges while preserving the interconnected structure of brain networks. For each participant, weighted functional connectivity matrices were generated for the meaningful, anomalous, and silence conditions. Paired statistical comparisons were then performed between the meaningful and silence conditions, as well as between the anomalous and silence conditions. Suprathreshold connections were first identified using edge-wise statistical testing, after which connected subnetworks were evaluated using permutation-based inference. Statistical significance was assessed at the network level following correction for multiple comparisons (Esmaelpoor et al., 2023). The NBS analysis was performed using a primary threshold of *t* = 2.5, extent-based component inference, and 5000 permutations.

### 2.8 Graph-Theoretical Characterization of Functional Connectivity Strength and Local Clustering

To characterize condition-related changes in functional network properties, average node strength and weighted clustering coefficient were calculated from the functional connectivity matrices. Average node strength was used to quantify overall connectivity strength across the network, whereas the signed weighted clustering coefficient was used to characterize local interconnectedness based on the strength and sign of triangular connectivity patterns. (Costantini & Perugini, 2014; Fornito et al., 2016).

The clustering coefficient quantifies the tendency of neighboring nodes to form locally interconnected clusters and reflects the degree of local integration and coordination within the network. Higher clustering coefficient values indicate stronger local interconnectedness among neighboring brain regions. Node strength was calculated as the sum of weighted connections associated with each node and was used as a complementary measure of overall network connectivity and integration. For each participant, graph metrics were computed from the weighted adjacency matrices corresponding to the meaningful, anomalous, and silence baseline conditions. Group-level comparisons between task and baseline conditions were performed using paired t-tests, with statistical significance defined as *p* < 0.05. These analyses were conducted to determine whether the task-related connectivity changes identified by Network-Based Statistics were accompanied by broader alterations in network integration properties.

## 3. Results

### 3.1 Behavioural Speech Recognition

Speech recognition performance differed significantly between the two sentence conditions (Figure 3). Across all participants, speech recognition scores decreased during the anomalous condition relative to the meaningful condition (paired t-test, *p* < 0.001). These findings demonstrate the benefit of semantic context during speech perception and confirm that the anomalous condition imposed greater linguistic processing demands than the meaningful condition.

**Figure 3:**
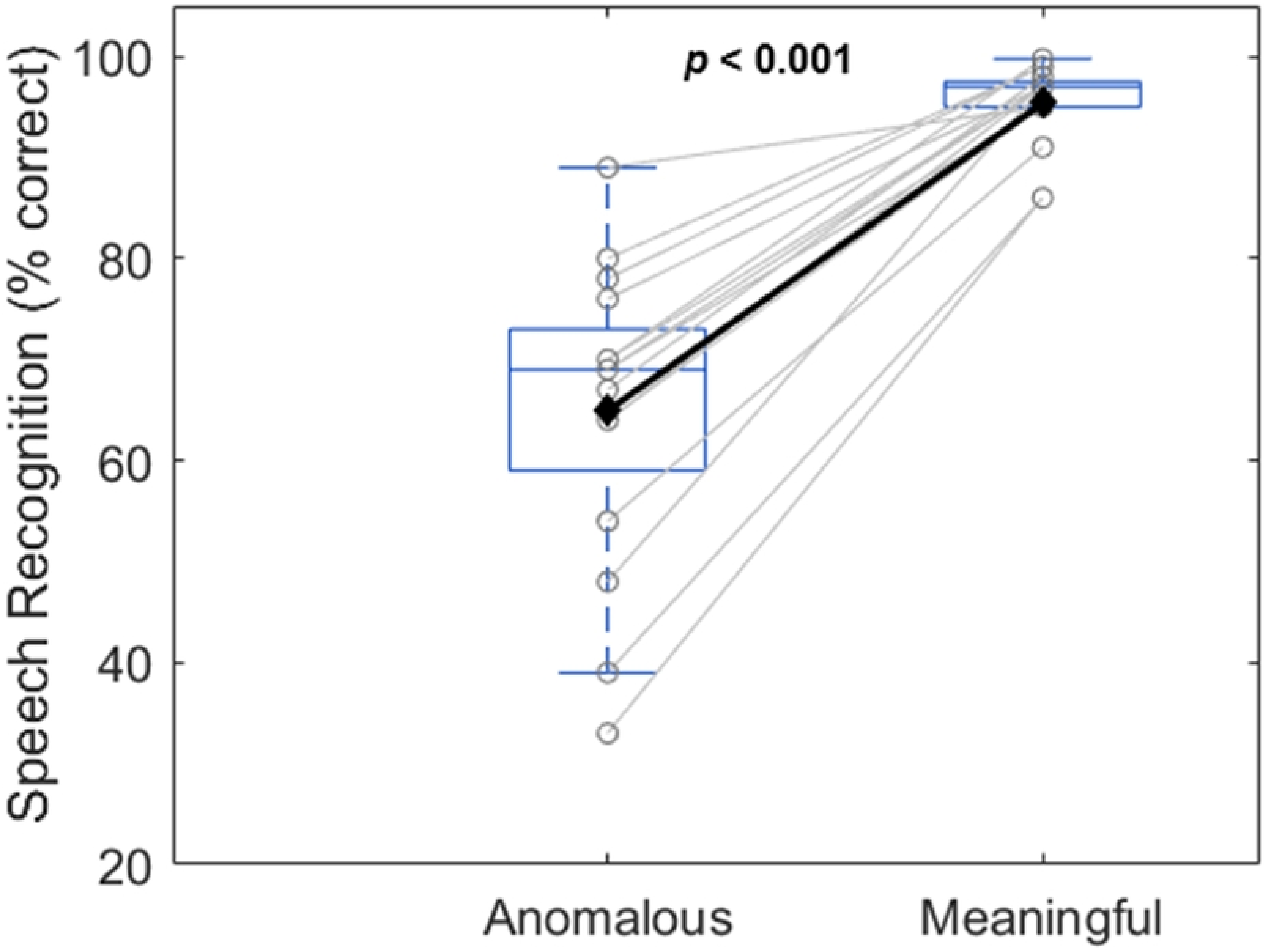
Speech recognition performance for meaningful and anomalous sentence conditions. Paired boxplots show individual participant recognition scores (% correct), with connecting lines indicating paired observations across conditions.

### 3.2 NBS Revealed Increased Connectivity During Anomalous Sentence Processing

NBS identified a significant subnetwork showing increased functional connectivity during anomalous sentence processing relative to the silence baseline (Figure 4.a). The detected component consisted of 27 nodes and 42 edges (*p* = 0.018). Further examination of the detected subnetwork revealed that connectivity changes were distributed across the three investigated regions of interest rather than confined to a single region (Figure 4b). Most detected edges (31 of 42; 73.8%) connected different ROIs, while the remaining 11 edges (26.2%) were located within MFG. No within-region connections were identified in STG or LIFG. When accounting for the number of possible connections, STG–LIFG exhibited the highest proportion of detected edges (14.3%), followed by LIFG–MFG (7.9%), MFG–MFG (5.8%), and STG–MFG (5.0%) (Figure 4.b). These findings characterize the detected component as a spatially distributed pattern of connectivity differences involving predominantly interregional connections. In contrast, no significant subnetworks were identified when comparing the meaningful condition with silence baseline.

**Figure 4.**
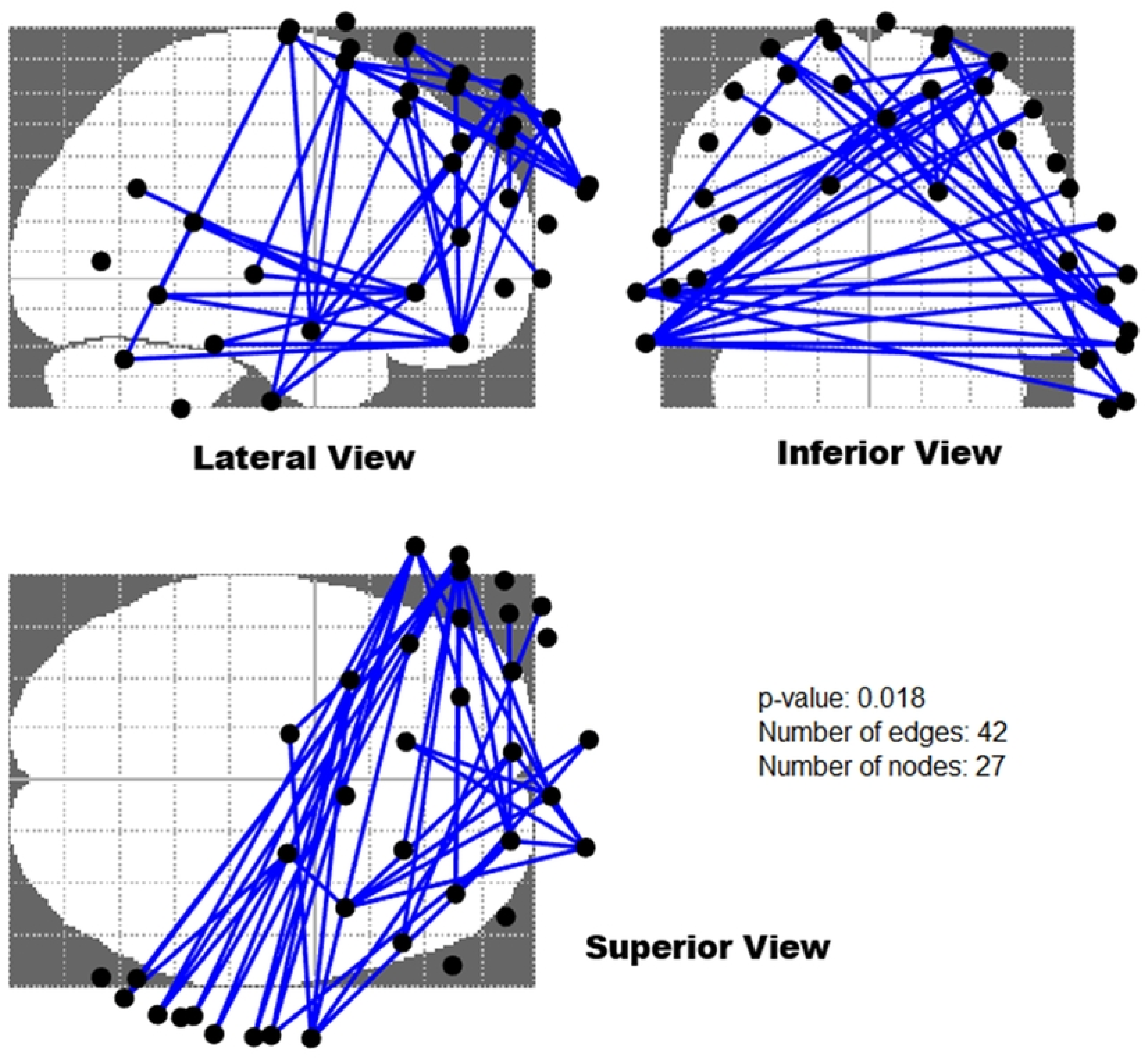
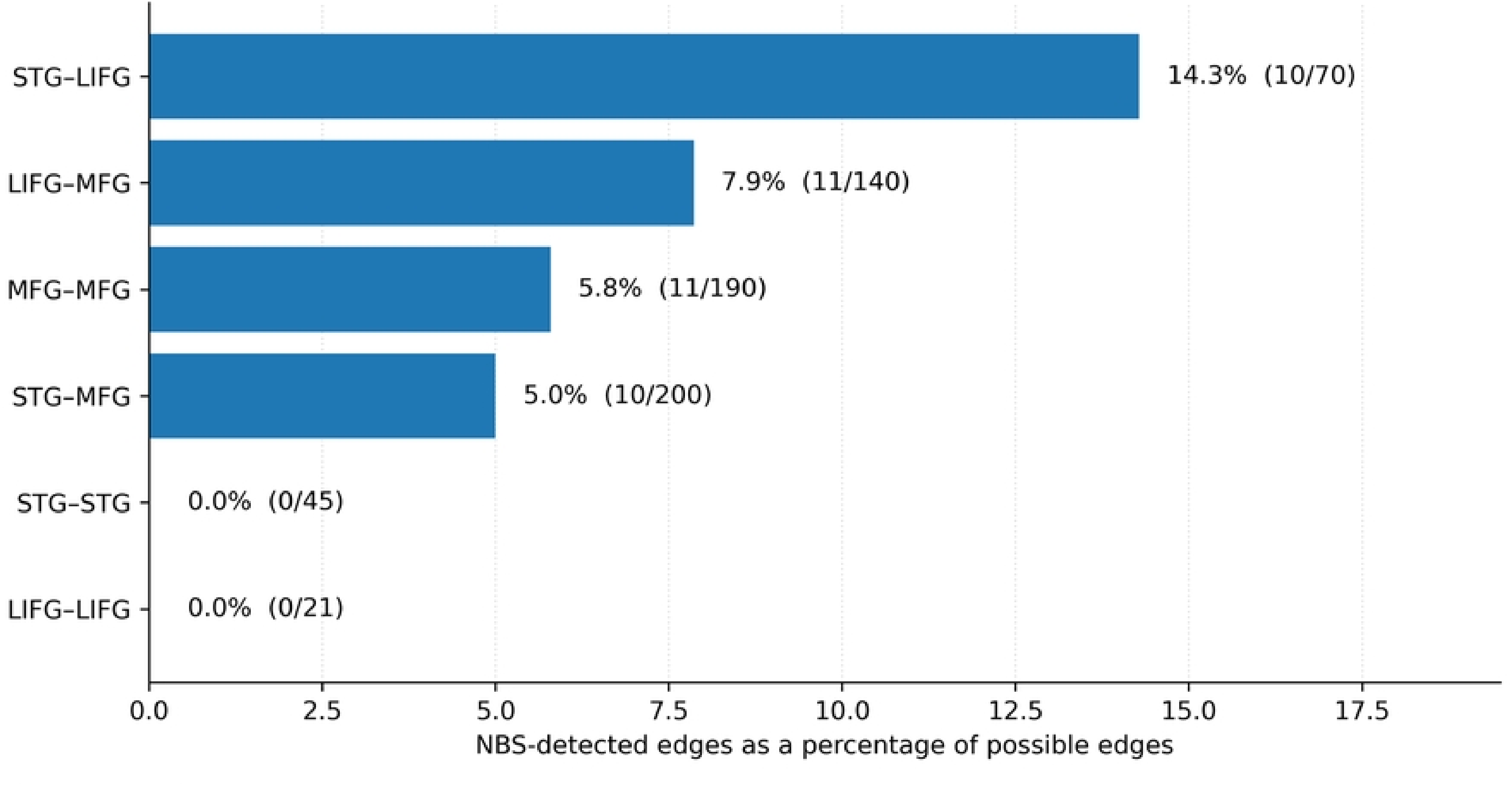
NBS-detected subnetwork and distribution of its connections across cortical regions. (a) Network-based statistics (NBS) identified a significant subnetwork exhibiting increased functional connectivity during anomalous sentence processing relative to silence (p = 0.018, corrected), comprising 27 nodes and 42 edges. Blue lines represent connections within the detected component. (b) Distribution of NBS-detected edges within and between regions of interest (ROIs), expressed as a percentage of the total possible edges for each ROI pair. Values in parentheses indicate the number of detected edges relative to the number of possible edges. (a) NBS-Detected Subnetwork (b) Distribution of NBS-Detected Edges Within and Between Regions of Interest

### 3.3. Changes in Mean Subnetwork Connectivity Across Experimental Conditions

To further characterize the condition-related connectivity changes identified by NBS, mean functional connectivity was calculated for each participant by averaging the connection weights across the 42 edges comprising the detected subnetwork. This measure was evaluated separately for the anomalous, meaningful, and silence conditions.

As illustrated in Figure 5, mean subnetwork connectivity was consistently higher during anomalous sentence processing than during silence across all 16 participants. A one-tailed paired t-test revealed a significant increase in mean connectivity during the anomalous condition (t(15) = 7.48, p < 0.001, Cohen’s d = 1.87), indicating a large effect size. In contrast, no statistically significant difference was observed between the meaningful and silence conditions (t(15) = 1.33, p = 0.204, Cohen’s d = 0.33), with less consistent connectivity changes across participants.

**Figure 5.**
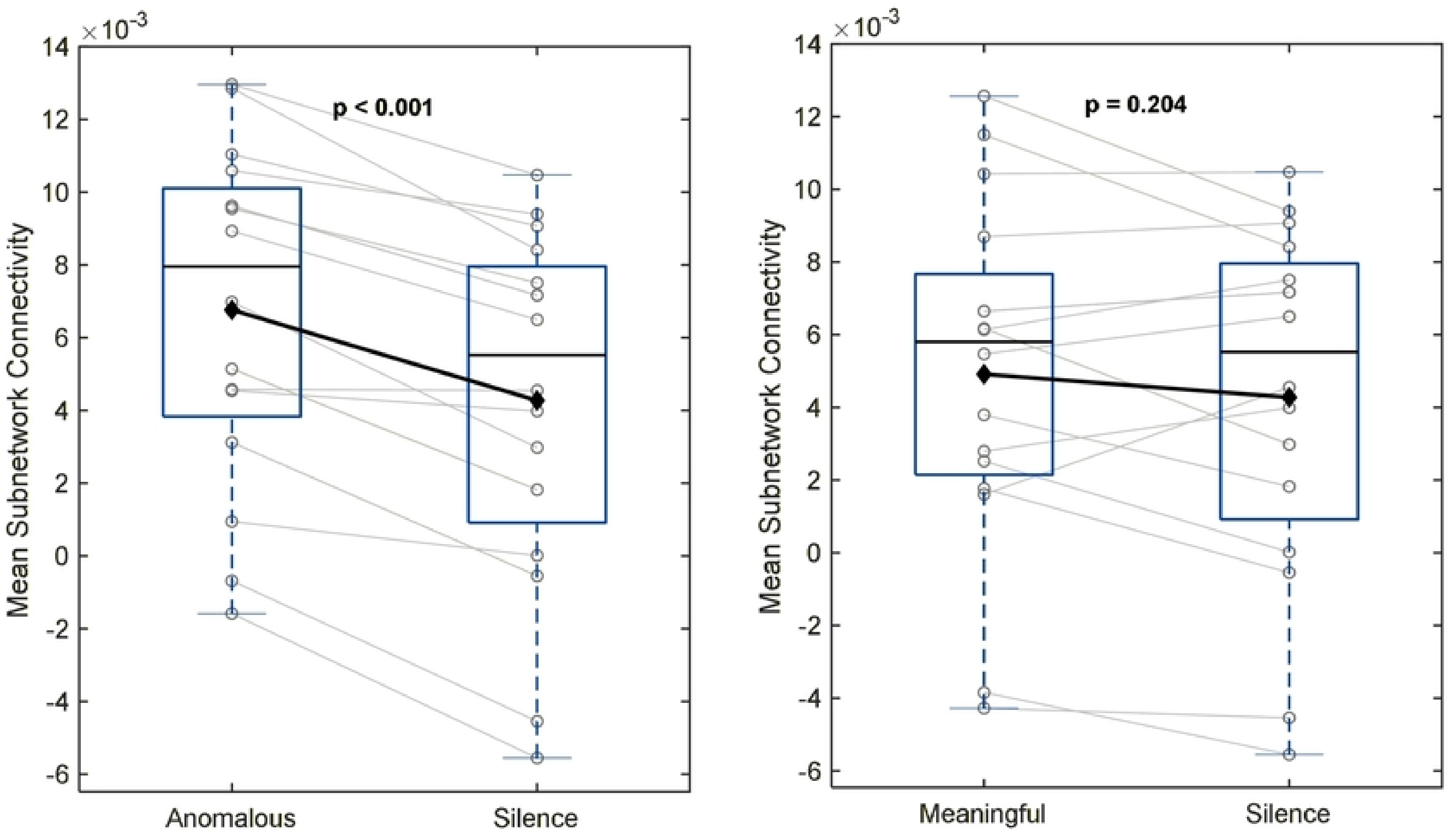
Mean subnetwork connectivity across experimental conditions. Paired comparisons of anomalous and meaningful sentence processing against silence. Gray lines represent individual participants, and black diamonds indicate group means. Connectivity increased consistently during the anomalous condition (p < 0.001), but not during the meaningful condition (p = 0.204).

These findings demonstrate a consistent enhancement of functional connectivity within the NBS-identified subnetwork during anomalous sentence processing, whereas meaningful sentence processing did not exhibit a comparable pattern. As the subnetwork was identified based on the anomalous-versus-silence contrast, these follow-up comparisons primarily characterize the magnitude and consistency of connectivity changes within the selected component.

### 3.4 Graph-Theoretical Characterization of Overall Connectivity Strength and Local Clustering

To further characterize condition-related changes in functional network properties, average node strength and weighted clustering coefficient were evaluated across experimental conditions (Figure 6). These measures were used to assess overall functional connectivity strength and local interconnectedness, respectively, complementing the subnetwork-level findings identified by NBS. Average clustering coefficient was significantly higher during the anomalous condition compared to silence baseline (*t*(15) = 2.04, *p* = 0.030, Cohen’s *d* = 0.51), indicating stronger local integration and coordination among interconnected brain regions. In contrast, the meaningful condition did not significantly differ from silence baseline (*t*(15) = 1.34, *p* = 0.101, Cohen’s *d* = 0.33).

**Figure 6.**
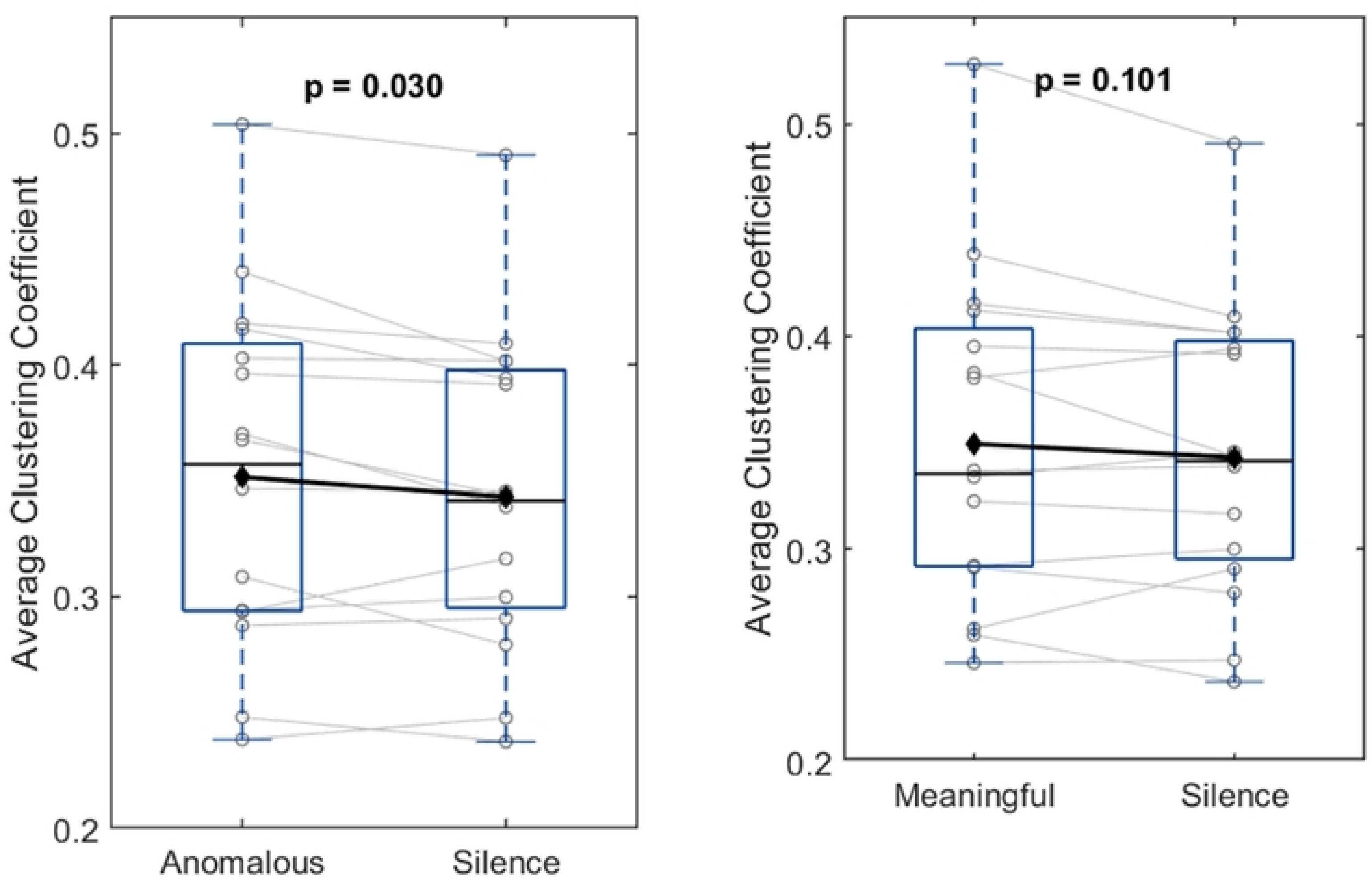
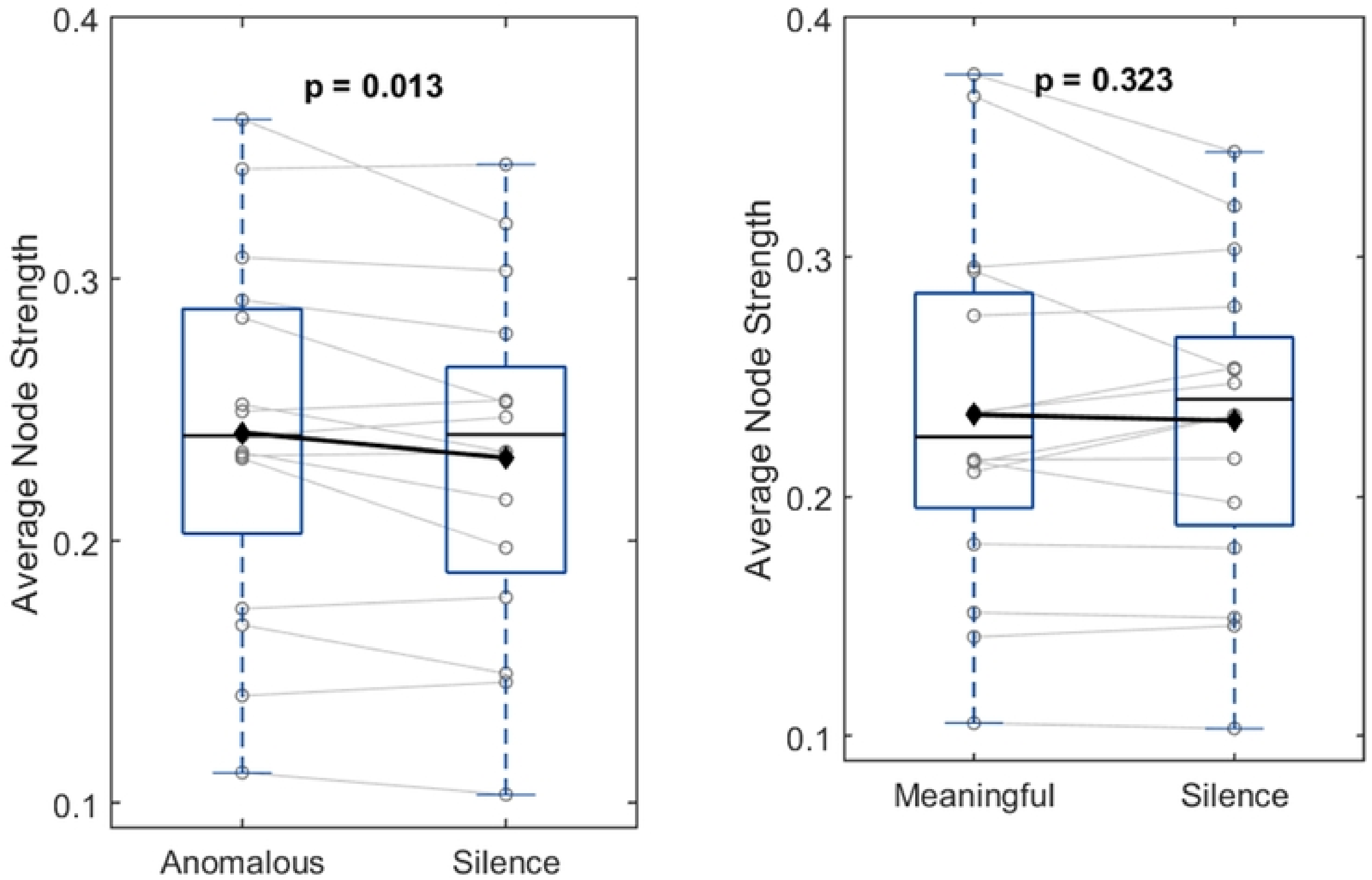
Graph-theoretical measures of network integration across experimental conditions. (a) Average clustering coefficient and (b) average node strength for anomalous, meaningful, and silence baseline conditions. Significant increases in both measures were observed during anomalous sentence processing relative to silence baseline, whereas meaningful sentence processing did not significantly differ from baseline. Gray lines represent paired subject-level changes. Black diamonds indicate group means. (a) Average clustering coefficient (b) Average Node Strength

Similarly, average node strength was significantly higher during anomalous sentence processing relative to silence baseline (*t*(15) = 2.49, *p* = 0.013, Cohen’s *d* = 0.62), suggesting enhanced overall network connectivity and integration during semantically incongruent processing. No significant difference in node strength was observed between the meaningful and silence conditions (*t*(15) = 0.47, *p* = 0.323, Cohen’s *d* = 0.12). Although both measures showed significant group-level increases during anomalous sentence processing, individual changes varied in magnitude and direction across participants. These findings provide complementary evidence of condition-related changes in overall connectivity strength and local clustering, alongside the more consistent connectivity enhancement observed within the NBS-identified subnetwork.

### 3.5 Brain–Behaviour Relationships

Exploratory correlation analyses were performed to investigate associations between mean functional connectivity within the NBS-identified subnetwork and behavioural measures of speech recognition and cognitive performance. Pearson correlation coefficients were calculated, with p-values adjusted for four comparisons. As illustrated in Figure 7, connectivity changes during anomalous sentence processing relative to silence showed a strong negative correlation with scaled working-memory scores (r = −0.69, adjusted p = 0.016). This finding indicates that participants with lower working-memory performance tended to exhibit greater increases in connectivity within the identified subnetwork. No significant associations were observed between subnetwork connectivity changes and speech-recognition performance after correction for multiple comparisons.

**Figure 7.**
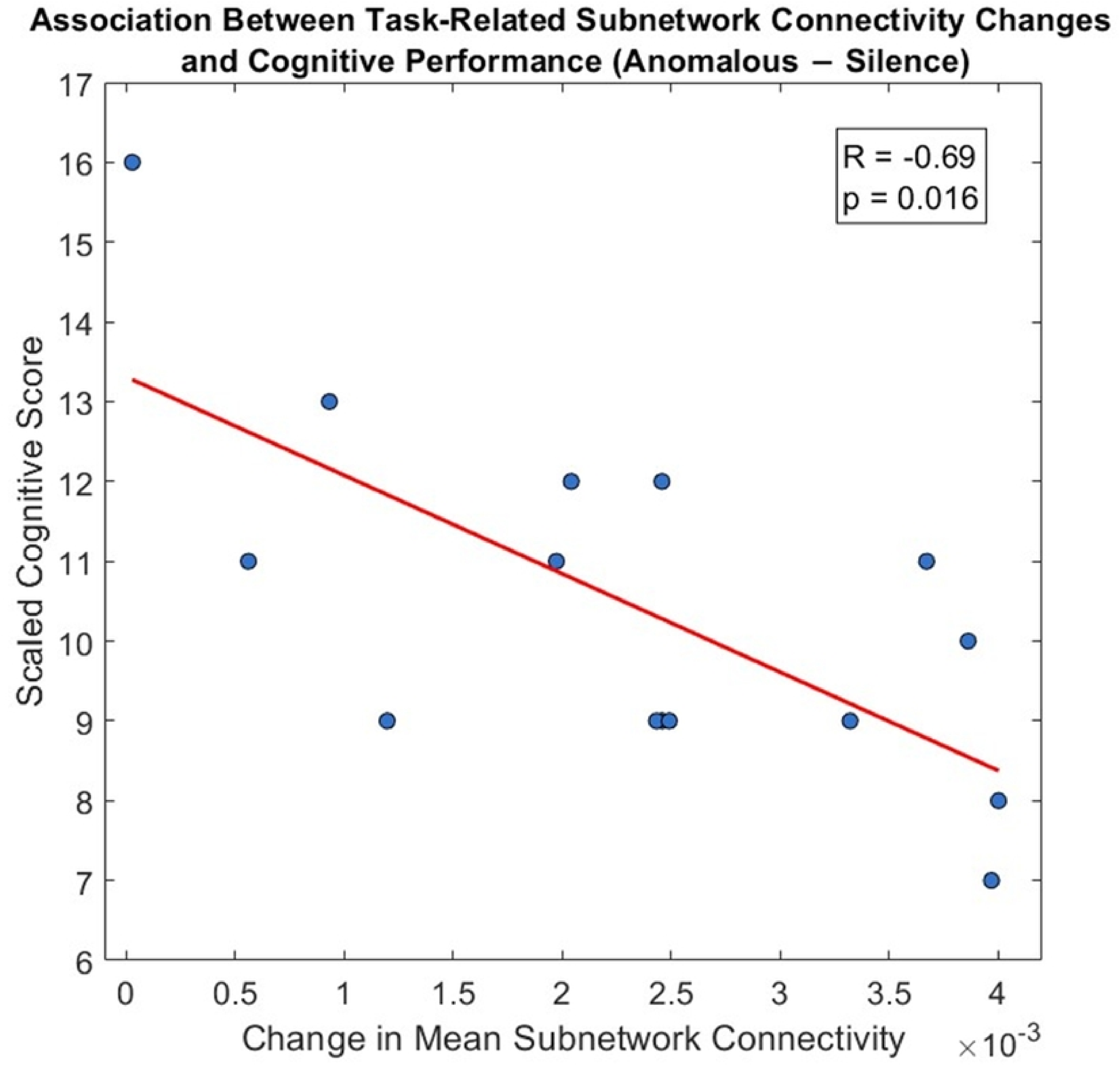
Association between task-related subnetwork connectivity changes and cognitive performance. Scatter plot showing the relationship between changes in mean connectivity within the NBS-identified subnetwork (anomalous − silence) and scaled cognitive scores across 16 CI users. The red line represents the linear regression fit (r = −0.69, adjusted p = 0.016).

## 4. Discussion

The present study investigated task-related functional connectivity during meaningful and anomalous sentence processing in cochlear implant (CI) users. Network-based statistics (NBS) identified a significant, spatially distributed frontotemporal subnetwork exhibiting increased functional connectivity during anomalous sentence processing relative to the silence baseline, whereas no significant subnetwork was detected for meaningful sentences. Further analysis revealed that mean connectivity within the identified subnetwork was consistently higher during the anomalous condition than during silence across participants, while no comparable pattern was observed for the meaningful condition. Importantly, the magnitude of connectivity enhancement was strongly and negatively correlated with scaled working-memory scores (r = −0.69, adjusted p = 0.016), indicating that participants with poorer working-memory performance exhibited greater increases in functional connectivity. This association may reflect greater reliance on working-memory processes when incoherent semantic cues limit the automaticity of speech comprehension. Together, these findings suggest that anomalous sentence processing is associated with enhanced functional coupling within a distributed frontotemporal subnetwork, with the magnitude of these changes related to individual differences in working-memory performance.

One possible explanation for these findings is that anomalous sentences place greater demands on semantic processing. Unlike meaningful sentences, anomalous sentences do not provide coherent contextual information that can facilitate comprehension. As a result, listeners cannot rely on established semantic relationships to guide interpretation and must instead engage additional cognitive resources to evaluate and integrate incoming linguistic information. This interpretation is consistent with behavioural studies demonstrating that anomalous speech is more difficult to process than meaningful speech and places greater demands on executive processes such as working memory, inhibitory control, and cognitive flexibility (Moberly et al., 2023; Moberly & Reed, 2019; Pisoni & Kronenberger, 2021).

The observed increase in subnetwork connectivity may also be interpreted within a predictive processing framework. During normal language comprehension, listeners continuously generate expectations about upcoming linguistic information based on sentence context and prior knowledge (Fernandez et al., 2024). Meaningful sentences support these predictions and facilitate efficient processing. In contrast, anomalous sentences violate contextual expectations, producing prediction errors that require additional evaluation and integration of linguistic information (Fernandez et al., 2024; Winn, 2016). The enhanced connectivity observed in the present study may therefore reflect the increased coordination among language-related brain regions required to resolve these prediction errors and maintain successful recognition of speech.

The spatial distribution of the identified subnetwork further supports this interpretation. Contemporary models of semantic cognition emphasize the importance of interactions between frontal regions involved in controlled retrieval and selection of information and temporal regions involved in semantic representation and language processing (Kuhnke et al., 2017; Liu et al., 2025). Consistent with this framework, the NBS-detected subnetwork was distributed across frontal and temporal regions, with most identified connections linking different regions of interest rather than being confined to individual regions. This pattern suggests that anomalous sentence processing is associated with enhanced functional coupling across distributed cortical regions involved in language processing, potentially reflecting increased demands on interregional coordination when semantic context is limited.

Such mechanisms may be particularly important in CI users. Because cochlear implants provide a degraded representation of speech, successful speech understanding often depends on compensatory top-down processes and the effective use of semantic context (Amichetti et al., 2018; Dingemanse & Goedegebure, 2019; Fernandez et al., 2024; Moberly & Reed, 2019; Patro & Mendel, 2018; Winn, 2016). When contextual support is reduced, as in anomalous sentences, greater coordination among language-related cortical regions may be required to maintain successful speech recognition. The increased frontotemporal integration observed in the present study may therefore reflect an adaptive neural response to increased semantic uncertainty during speech perception.

In contrast to the absence of significant associations with speech-recognition performance, a significant negative correlation was observed between changes in mean connectivity within the NBS-identified subnetwork during anomalous sentence processing relative to silence and scaled working memory performance scores. Although increased subnetwork connectivity was observed across all participants, those with lower cognitive scores exhibited greater connectivity enhancement. This finding suggests that the magnitude of task-related functional connectivity changes is associated with individual cognitive abilities. One possible interpretation is that participants with poorer working memory performance may require greater functional coupling among distributed cortical regions when processing semantically challenging speech. However, this association does not establish whether the increased connectivity reflects compensatory mechanisms or differences in processing efficiency. Notably, no significant relationship was observed between subnetwork connectivity changes and speech-recognition performance. This may partly reflect the ceiling effects observed for meaningful sentence recognition, as well as the fact that speech-recognition scores were obtained during a separate clinical assessment rather than during the fNIRS experiment. Together, these findings suggest that task-related connectivity modulation within the identified subnetwork may be more closely associated with individual cognitive performance than with speech-recognition outcomes, although further investigation is needed to establish the specificity and physiological significance of this relationship.

The present findings further highlight the value of functional connectivity approaches for investigating speech and language processing in CI users. Previous studies have demonstrated cortical reorganization and cross-modal plasticity following cochlear implantation, with connectivity between auditory and visual cortical regions associated with speech-recognition performance (L.-C. Chen et al., 2017; Fullerton et al., 2023). Moreover, task-based fNIRS investigations have identified differences in speech-processing network organization across CI populations and listening conditions (Y. Chen et al., 2024; Esmaelpoor et al., 2025), while resting-state and dynamic functional connectivity measures have also been associated with speech outcomes (Esmaelpoor et al., 2024).

The present study extends this framework to semantic language processing, demonstrating that functional connectivity can also capture network-level responses to increased linguistic demands. Unlike approaches focused solely on behavioural performance or regional cortical activation, functional connectivity provides complementary information regarding interactions among distributed brain regions. By combining a hypothesis-free network-level approach using NBS with graph-theoretical measures, the present study was able to characterize both localized and global changes in frontotemporal network organization associated with anomalous sentence processing.

In summary, anomalous sentence processing was associated with increased frontotemporal functional connectivity and network integration in CI users. Compared with meaningful speech, anomalous sentences elicited stronger interactions among frontal and temporal language regions, suggesting greater recruitment of distributed language-processing mechanisms. These findings provide new evidence that semantically challenging speech engages enhanced network-level coordination in CI users and demonstrate the utility of functional connectivity analyses for investigating the neural mechanisms underlying speech comprehension under increased semantic demands.

This study has various limitations. First, the relatively small sample size (16 CI users) and heterogeneity in hearing history and implantation characteristics may limit the generalizability of the findings. To partially account for differences related to the side of implantation, the fNIRS montage was adapted for each participant to provide coverage of the superior temporal region contralateral to the implanted ear. However, this approach may not fully account for the variability associated with individual hearing histories and implantation characteristics. Second, functional connectivity was estimated from task-related haemodynamic signals without explicitly removing stimulus-evoked responses. Given the multistage experimental paradigm, accurately modelling and separating the haemodynamic contributions of individual task components was challenging. Consequently, the observed connectivity changes may reflect both shared task-evoked activity and ongoing functional coupling between cortical regions (Cole et al., 2019; Esmaelpoor et al., 2025).

## 5. Conclusion

In summary, anomalous sentence processing was associated with enhanced functional connectivity within a distributed frontotemporal subnetwork in cochlear implant (CI) users. Relative to the silence baseline, mean connectivity within the NBS-identified subnetwork increased consistently across all participants during anomalous sentence processing, whereas no comparable pattern was observed for meaningful sentences. Importantly, the magnitude of connectivity enhancement was strongly and negatively associated with working memory performance, with greater connectivity increases observed in participants with lower cognitive scores. Complementary graph-theoretical analyses also revealed increased overall connectivity strength and local clustering during anomalous sentence processing. Together, these findings suggest that semantically challenging speech is associated with enhanced functional coupling across distributed frontal and temporal regions, with individual differences in connectivity modulation related to cognitive abilities. More broadly, this study highlights the potential of task-based fNIRS connectivity analysis for investigating relationships between functional brain network responses and cognitive performance in CI users.

## Acknowledgments

Research reported in this publication was supported by the National Institute on Deafness and Other Communication Disorders of the National Institutes of Health under award number R21DC021262 (PI: Maureen J Shader). The authors would also like to thank Sandy Snyder for assistance with data collection.

## Notes

### Competing Interest Statement

The authors have declared no competing interest.

